# IFNβ increases E-cadherin and Promotes Spread of *Shigella flexneri* in cultured cell monolayers

**DOI:** 10.64898/2026.12.16.774463

**Authors:** Ellen B. Gouws, Jennifer Poo, Grace Kago, Alexandra R. Mey, Blerta Xhemalce, Shelley M. Payne

## Abstract

While pretreatment of cultured cells with IFNβ is known to reduce their invasion by *Shigella spp.*, we show that the bacteria that do invade spread faster in IFNβ-treated monolayers. There were no changes in *Shigella flexneri* virulence gene expression in response to IFNβ during infection; however, the larger plaques formed by *S. flexneri* correlated with higher levels of the adherens junction protein E-cadherin in IFNβ-treated Henle-407 cells. Expression of CDH1, which encodes E-cadherin, and levels of E-cadherin protein on the surface of the epithelial cells were significantly higher in Henle-407 cells treated with IFNβ than in untreated cells.

Overexpression of CDH1 in Henle-407 cells also resulted in larger plaques, even in the absence of IFNβ, showing that an increase in the E-cadherin level is sufficient to increase spread of *S. flexneri* in the monolayers. The effects of IFNβ on CDH1 expression and *S. flexneri* spread were detected in additional cells lines, including polarized Caco-2 cells, although the basal levels of CDH1 expression varied significantly among these cell lines. The effects of IFNβ on plaque size and CDH1 expression required the STAT1 pathway, which is known to mediate IFNβ signaling. Invasion of cultured epithelial cells by *Listeria monocytogenes*, which uses E-cadherin as a receptor, was greatly stimulated by IFNβ. Increased E-cadherin, either through IFNβ treatment or by CDH1 overexpression, also promoted cell-to-cell spread of *L. monocytogenes*, supporting that the cytosolic bacterial pathogens *Shigella and Listeria* may have similar host cell requirements for movement into neighboring cells.

**Importance:** Interferon β (IFNβ ) is an important component of the human innate immune response to viral infections, but its role in bacterial infections is less well known. We found that IFNβ increased the spread of the human intracellular pathogens *Shigella flexneri* and *Listeria monocytogenes* following invasion of human cell monolayers. Increased bacterial spread correlated with increased E-cadherin in the host cells in response to IFNβ, and increasing E-cadherin in the absence of IFNβ was sufficient to enhance the spread of the bacteria.

Morphological changes in the monolayer in response to IFNβ suggest that elevated E-cadherin may increase adherens junction attachments between the epithelial cells, facilitating cell-to-cell spread of both *S. flexneri* and *L. monocytogenes*.

## Introduction

Diarrheal illness is a leading cause of malnutrition and death worldwide, particularly in children under the age of 5 (1). A significant proportion of global deaths from diarrheal disease can be attributed to infections with *Shigella spp.*, which cause more than 150 million cases and over 200,000 deaths annually (2). In the United States, more than 500,000 cases of *Shigella* infection occur each year, resulting in thousands of hospitalizations and a significant number of deaths (3). Many of these infections are due to multidrug-resistant strains (4), and there is currently no available, effective vaccine against *Shigella* (https://www.who.int/teams/immunization-vaccines-and-biologicals/diseases/shigella).

Shigellosis is characterized by abdominal pain, fever, and bloody diarrhea (5). *Shigella spp.* initiate disease by invading the colonic epithelium (6), and they are highly infectious, with as few as 10-100 bacteria causing disease (7). All *Shigella spp.*, including *Shigella flexneri*, use a Type 3 Secretion System (T3SS) and secreted effector proteins to induce uptake by the enterocyte via endocytosis. The T3SS structural components, effector proteins, and other virulence factors are encoded on a large virulence plasmid (6, 8). Following uptake into the host cell, the bacteria lyse the endocytic vacuole and are able to replicate within the host cell cytosol (9). This distinguishes them from most other bacterial intracellular pathogens, which remain in the vacuole and are unable to replicate in the cytoplasm (10). *S. flexneri* is non-motile but is able to spread to adjacent cells in the colonic epithelium using host actin-based motility (11). The polarly localized *S. flexneri* surface protein IcsA recruits host cell Arp2/3 and N-WASP to initiate actin tail formation at one pole of the bacterial cell, propelling the bacterium forward and ultimately into neighboring cells (11, 12). Cell-to-cell spread occurs at adherens junctions, where the bacteria form membrane-enclosed protrusions into the adjacent cell (13, 14). Adherens junctions, which are crucial in tissue formation and stability, contain proteins such as cadherins, vinculin, and β-catenin that promote cellular tension and cell-to-cell adhesion (15, 16). *S. flexneri* interacts with these junctions (17) using the effector protein IpaC, which interacts with β-catenin to reduce cellular tension (18) IpaC binds to β-catenin, altering the β-catenin-cadherin interaction and allowing the formation of *Shigella*-containing protrusions (18, 19). The adherens junction protein E-cadherin is crucial for *S. flexneri* spread, and lack of E-cadherin results in loss of protrusion formation and inability of the bacteria to move into adjacent cells (13, 20).

*Shigella* infection is characterized by a strong host innate immune response, and the bacteria have virulence factors which help them avoid clearance by these host defense mechanisms (21). Although there is a large influx of neutrophils at the site of infection, control of *Shigella* infection depends more on the response of macrophages than neutrophils, as shown in a recently developed mouse model of shigellosis (22). The bacteria may be phagocytosed by resident macrophages in the intestine but avoid being killed following phagocytosis by inducing pyroptosis of macrophages (23–25). Uninfected macrophages respond to *Shigella* antigens by releasing interleukins (26–31) , including IL-12 (32). IL-12, induced via Toll-like receptor (TLR) responses, stimulates type II IFN (IFNγ) secretion, leading to the proinflammatory response that is critical to controlling the infection (32–34).

Invasion of the colonic enterocytes allow the bacteria to evade much of the extracellular innate immune response; however, once the bacteria have gained access to the cell cytoplasm, cytosolic pattern recognition receptors sense components of the bacteria to initiate additional innate immune responses, including pyroptosis. *Shigella* have virulence factors that interfere with these innate host defense mechanisms, allowing the bacteria to establish infection. For example, OspG promotes ubiquitination of the cytoskeletal septin proteins thereby inhibiting formation of septin cages, which serve to entrap cytosolic bacteria (35). Another important group of virulence proteins that help dampen host immune responses belong to the IpaH family (36). IpaH9.8, which has E3 ligase activity, degrades guanylate-binding proteins (GBP) that inhibit *Shigella* actin-based motility and activate caspase (37–39), and IpaH7.8 blocks pyroptosis of infected epithelial cells by targeting gasdermin D for degradation (40, 41).

Interferons (IFNs) are a class of immune modulators that are crucial for sensing and combatting both viral and bacterial infections. IFNγ, a type II IFN, triggers a proinflammatory innate immune response and has been characterized in shigellosis and other bacterial infections (42–44) Conversely, type I IFNs have been best characterized for their role in viral infections and antiviral defense. There is increasing evidence, however, that type 1 IFNs (IFNα and IFNβ) may also be produced by the host during bacterial infections (45) and alter the course of the infections, both in vitro and in vivo (46, 47). *Listeria monocytogenes*, which, like *Shigella spp*., invades host cells, replicates in the cytosol, and moves from cell to cell via actin polymerization (albeit using distinct bacterial effector proteins), induces a type 1 IFN response upon entry into the cytosol of murine fibroblasts (48) and macrophages (49–51). Further, type 1 IFN increases cell-to-cell spread of the bacteria in cultured macrophages (52). One mechanism by which type I IFN promotes the spread of *L. monocytogenes* is through increased formation of actin tails and increased protrusion formation, critical steps in the intracellular mobility and spread of *L. monocytogenes* from the infected cell to neighboring cells (52). Thus, *Listeria* appears to exploit the type I IFN response to promote its pathogenesis.

*S. flexneri* infection also has been shown to elicit a type I IFN response in mouse embryo fibroblasts (34) and in human epithelial cells (53) in culture. A protective effect of type I IFN on host cells has been observed with *Shigella* infection at the invasion stage and during intracellular growth. Pretreatment of epithelial cells with IFNα or IFNβ results in reduced infectivity by *S. flexneri* (54) and in reduced numbers of intracellular *S. flexneri* (40) and *Shigella sonnei* (55) at 5 h post-infection in some epithelial cell lines. Reduced invasion and intracellular growth of *S. flexneri* in the presence of type I IFN was shown to result from increased expression of the interferon-stimulated gene (ISG) viperin (53).

In this study we show that, while IFNβ decreases invasion of cultured epithelial cells by *S. flexneri*, it enhances the intercellular spread of the bacteria. Intercellular spread of *L. monocytogenes* was also increased in response to IFNβ. We demonstrate that one key factor in the effects of IFNβ on both *S. flexneri* and *L. monocytogenes* infection is the increased expression of host cell E-cadherin. Higher amounts of E-cadherin in response to IFNβ correlated with increased bacterial cell-to-cell spread in multiple cells lines. Notably, in a transfected cell line expressing a high basal level of E-cadherin, intercellular spread was very high, even in the absence of IFNβ treatment. Thus, altered levels of E-cadherin in response to Type I IFN emerge as a determining factor in intercellular movement of the cytosolic pathogens *Shigella* and *Listeria*.

## Results

Previous studies have shown that pretreating cultured epithelial cells with type 1 IFN decreases *S. flexneri* invasion of host cell monolayers (53–55) and reduced the number of intracellular *S. sonnei* at 5 h post-invasion (44). However, the effects of type I IFNs on subsequent steps in *Shigella* pathogenesis were not determined. We confirmed the inhibitory effect of IFNβ on *S. flexneri* infection in monolayers of Henle-407 cells by comparing monolayers pre-treated with BSA (the carrier protein control) or IFNβ prior to infection with *S. flexneri.* Following infection and subsequent gentamicin treatment to kill any remaining extracellular *S. flexneri*, the percent of bacteria that invaded the host cell monolayer was determined. As was shown previously (53), pretreatment of Henle-monolayers with IFNβ resulted in a significant decrease in invasion by *S. flexneri* (Fig. 1A). To determine whether IFNβ also affected spread of *S. flexneri* into neighboring cells following invasion, we used a plaque assay to assess cell-to-cell spread. In order to separate the effects of IFNβ on invasion from any effects on subsequent spread in this assay, the IFNβ was added after the bacteria had invaded the cells (Fig. 1B). The infected monolayers, with or without IFNβ, were incubated for 72h, and the sizes of the plaques in monolayers treated with IFNβ were significantly larger than those in the BSA-treated, control monolayers (Fig. 1C). Plaques in the Henle-407 monolayers infected with mCherry-expressing *S. flexneri* were visualized by fluorescent imaging, and comparing IFNβ- and BSA-treated monolayers, it is apparent that the bacteria have spread farther in the IFNβ-treated monolayer (Fig 1D). These results indicate that, although pretreatment with IFNβ decreased *S. flexneri* invasion, IFNβ treatment resulted in increased *S. flexneri* spread in the infected monolayer.

**Figure 1:**
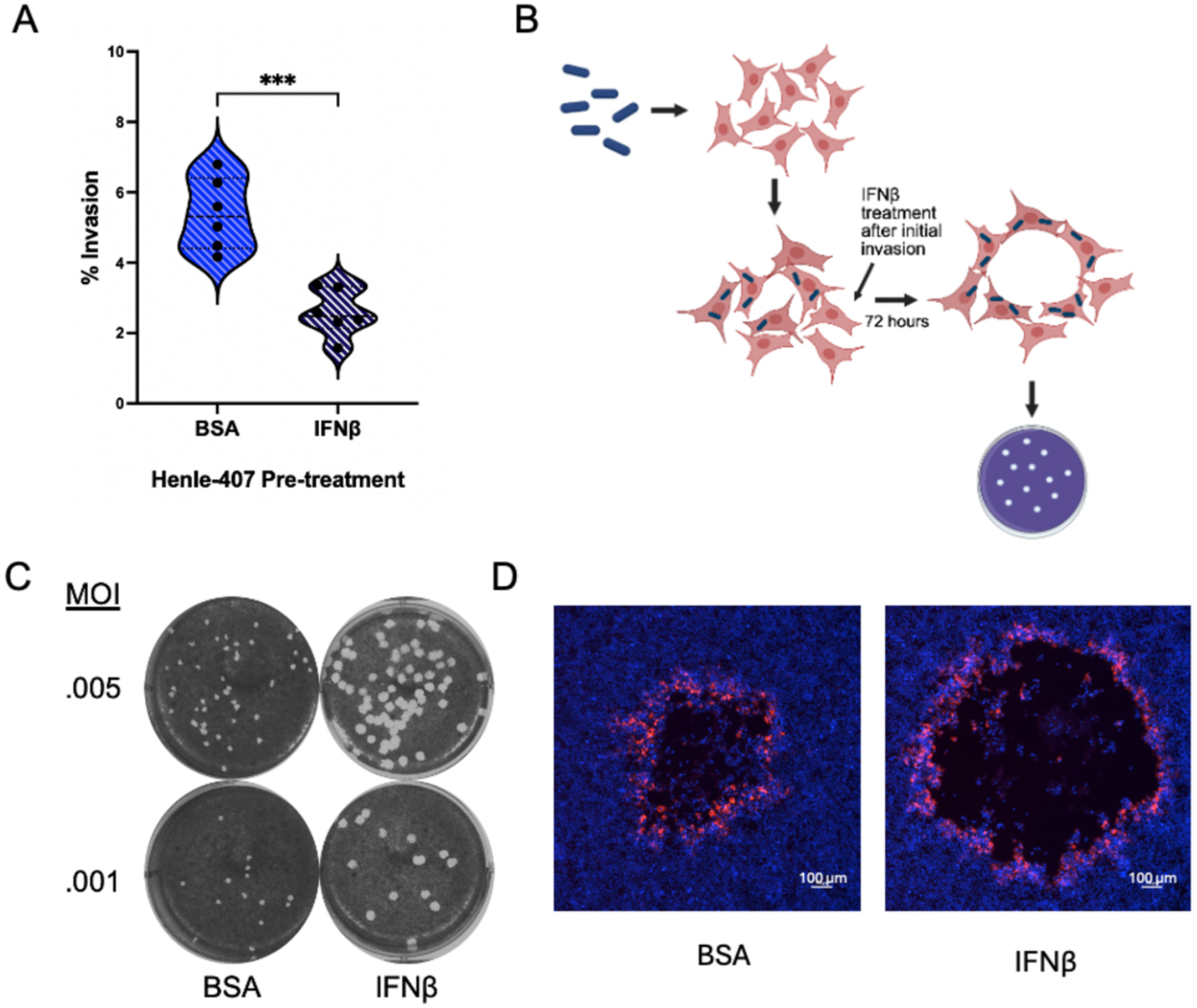
Type 1 IFN decreases *S. flexneri* invasion but increases spread. A. Invasion of *S. flexneri* in Henle-407 monolayers pretreated with 500U/mL IFNβ. Percent invasion represents the number of intracellular *S. flexneri* recovered after 1.5 h incubation divided by the total number of *S. flexneri* initially added. Bacteria were added at an MOI of 100. Data represent three biological replicates with two technical replicates in each experiment (***) p-value < 0.001 by analysis of variance (ANOVA) using Graph Pad Prism. B. Schematic of *S. flexneri* plaque assay C. Plaque assay of Henle-407 monolayers infected with *S. flexneri* at an MOI of 0.005 (top row) and 0.001 (bottom row). Monolayers were treated with BSA or 500U/mL IFNβ after initial *S. flexneri* invasion, incubated for 72hrs, and stained with Giemsa and imaged. D. Individual plaques in the Henle-407 monolayer were visualized by fluorescent imaging. Henle-407 monolayers were infected with an MOI of 0.005 *S. flexneri/*pmCherry and treated with BSA or 500U /mL IFNβ after initial invasion. Plaques were imaged after 72 h incubation. Bar =100 μm.

Spread of *S. flexneri* in the monolayer involves the polymerization of an actin tail at one pole of the bacterium, propelling the bacterium into the neighboring cell. Cell-to-cell spread of *S. flexneri* requires several virulence proteins, including IcsA (11), the surface protein that initiates actin tail formation, and Ipa proteins, which interact with adherens junctions proteins to initiate protrusions into neighboring cells (18, 56). To determine whether the increase in cell-to-cell spread is associated with an increase in the expression of known *Shigella* virulence genes, expression was compared by RT-qPCR in *S. flexneri* replicating in IFNβ-treated versus untreated Henle-407 cell monolayers (Fig. 2A). There was no significant change in expression of any of the tested *S. flexneri* virulence genes, including *icsA*. To test directly whether there were any effects of IFNβ on actin tail formation, actin tails were visualized using phalloidin, which stains the host cell actin cytoskeleton as well as any actin tails on the intracellular bacteria. We did not detect a qualitative change in *S. flexneri* actin tail formation in IFNβ-treated versus BSA-treated cells (Fig. 2B), and there was no difference in percent of bacteria with actin tails in cells treated with IFNβ versus BSA (Fig. 2C). However, there did appear to be a difference in the host cell membranes with more projections at the surface of the IFNβ-treated cells (Fig. 2B).

**Figure 2:**
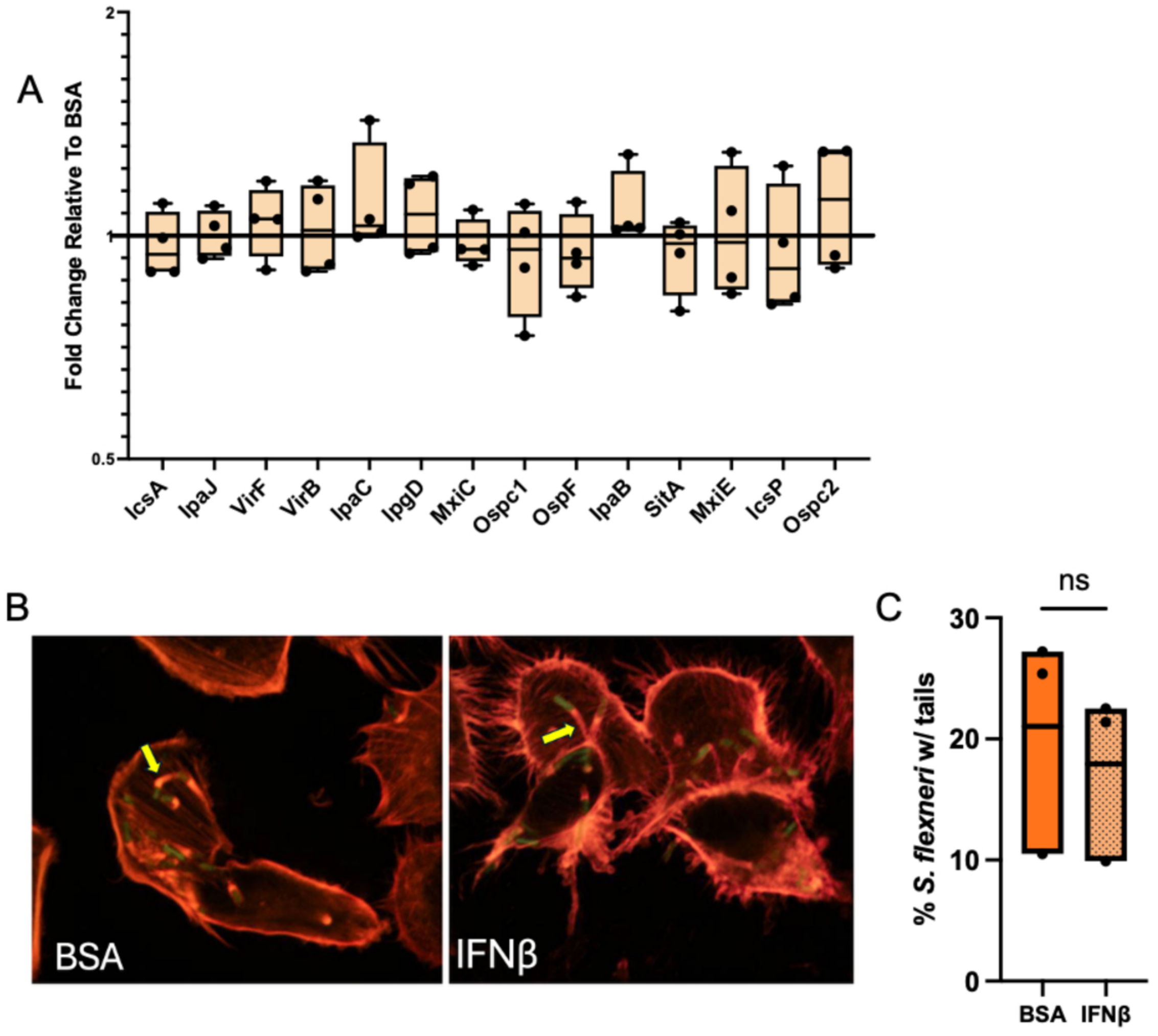
IFNβ treatment of host cells does not affect *S. flexneri* virulence gene expression or actin tail formation. **A.** Expression of *S. flexneri* virulence genes by RTqPCR was determined using RNA collected from *S. flexneri* replicating in Henle-407 cell monolayers treated with 500U/mL IFNβ or BSA control. Data were collected from four biological replicates. **B.** Fluorescent microscopy of phalloidin-stained Henle-407 cells infected with *S. flexneri* expressing GFP and treated with BSA or 500U/mL IFNβ for 4 h post invasion. Yellow arrows indicate representative *S. flexneri* actin tails. **C.** Percent actin tails was calculated by visualizing 100 bacteria in each of three biological replicates and determining the number with actin tails (bacteria with tails/total bacteria). Significance was determined by t-test using Graph Pad Prism.

Uninfected Henle-407 cells also were treated with IFNβ for 24 h to determine whether there were changes in the morphology of the cells in the monolayer or in the expression of genes encoding actin and actin-associated proteins, independent of the effects of the intracellular bacteria (Fig. 3). Uninfected, IFNβ-treated Henle-407 cells stained with phalloidin showed changes in morphology, and the IFNβ-treated cells showed more clustering of the cells and cell-cell interactions (Fig. 3A), suggesting changes in actin distribution or in the adherens junctions. Actin based motility is required for intracellular movement of the bacteria, which subsequently interact with adherens junction proteins, including cadherins, to induce projections into neighboring cells (14, 18, 20). Measurement of gene expression by RT-qPCR indicated that there was no significant change in expression of any of the host cell genes encoding proteins involved in actin tail formation, including actinin, NWASP, and Arp2/3 (Fig. 3B). A control gene, CXCL10, which is known to be induced by IFNβ (57), showed a greater than 300-fold increase in gene expression following IFNβ treatment, indicating that the cells were responding to IFNβ. In contrast, expression of CDH1, encoding the adherens junction protein E-cadherin, which is required for intercellular spread of the bacteria, was significantly increased in IFNβ-treated cells (Fig. 4A). No differences were detected in the expression of other adherens junction genes, including VIN (vinculin), or CTNNA1/B1 (α/β-catenin) (Fig. 4A).

**Figure 3:**
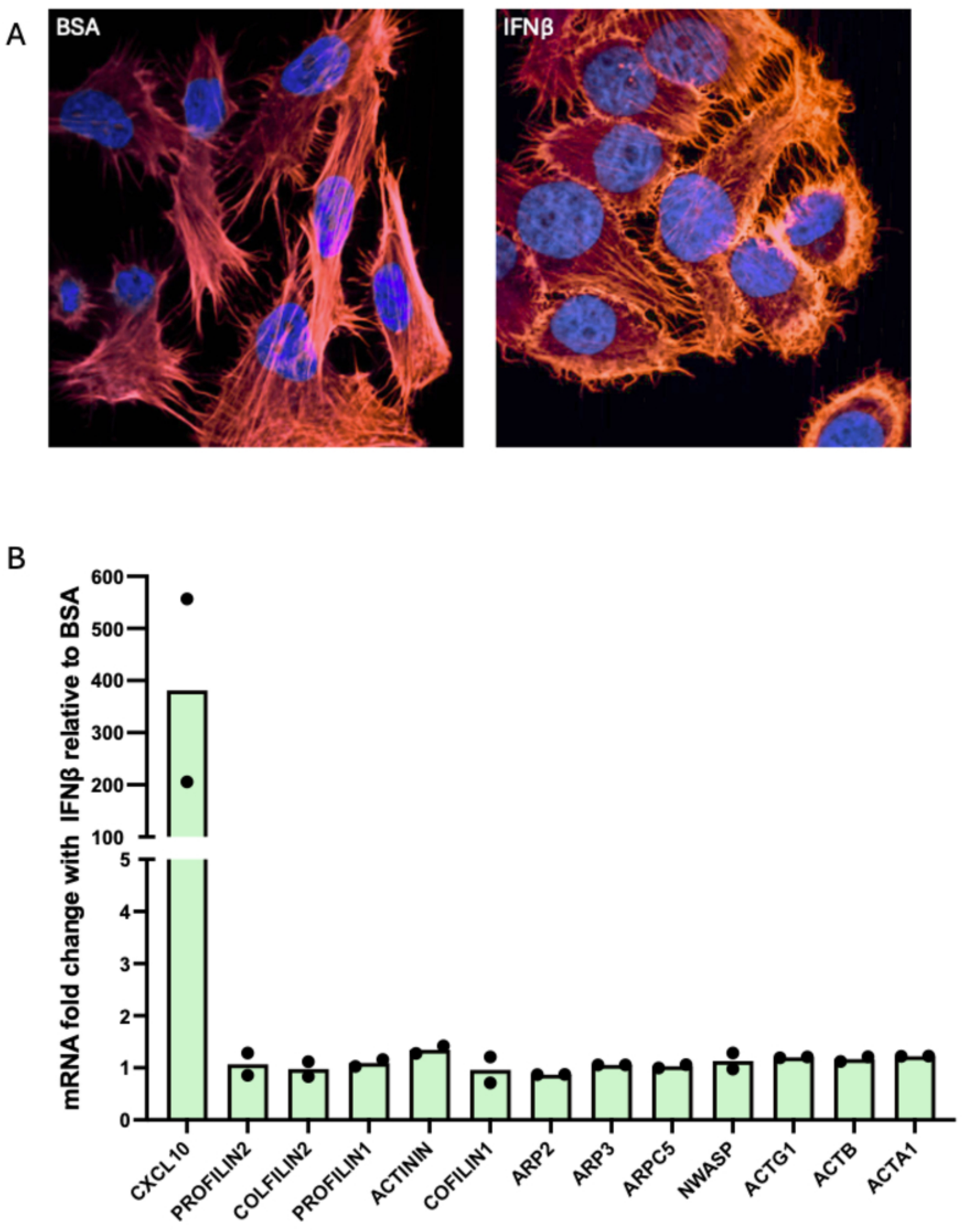
IFNβ alters the host cell morphology but does not affect host cell actin gene expression. **A.** Fluorescent microscopy was performed on phalloidin-stained Henle-407 cells treated with BSA or 500U/mL IFNβ for 4 h. Nuclei were stained with NuncBlue and visualized with the 405nm excitation laser. Phalloidin stain was visualized using 561nm excitation laser. **B.** Expression of actin-related genes was determined by RTqPCR of RNA collected from Henle-407 cell monolayers infected with *S. flexneri* and treated with 500U/mL IFNβ or BSA for 4 h. CXCL10 was the positive control for IFNβ stimulation. Data were collected from two biological replicates.

**Figure 4:**
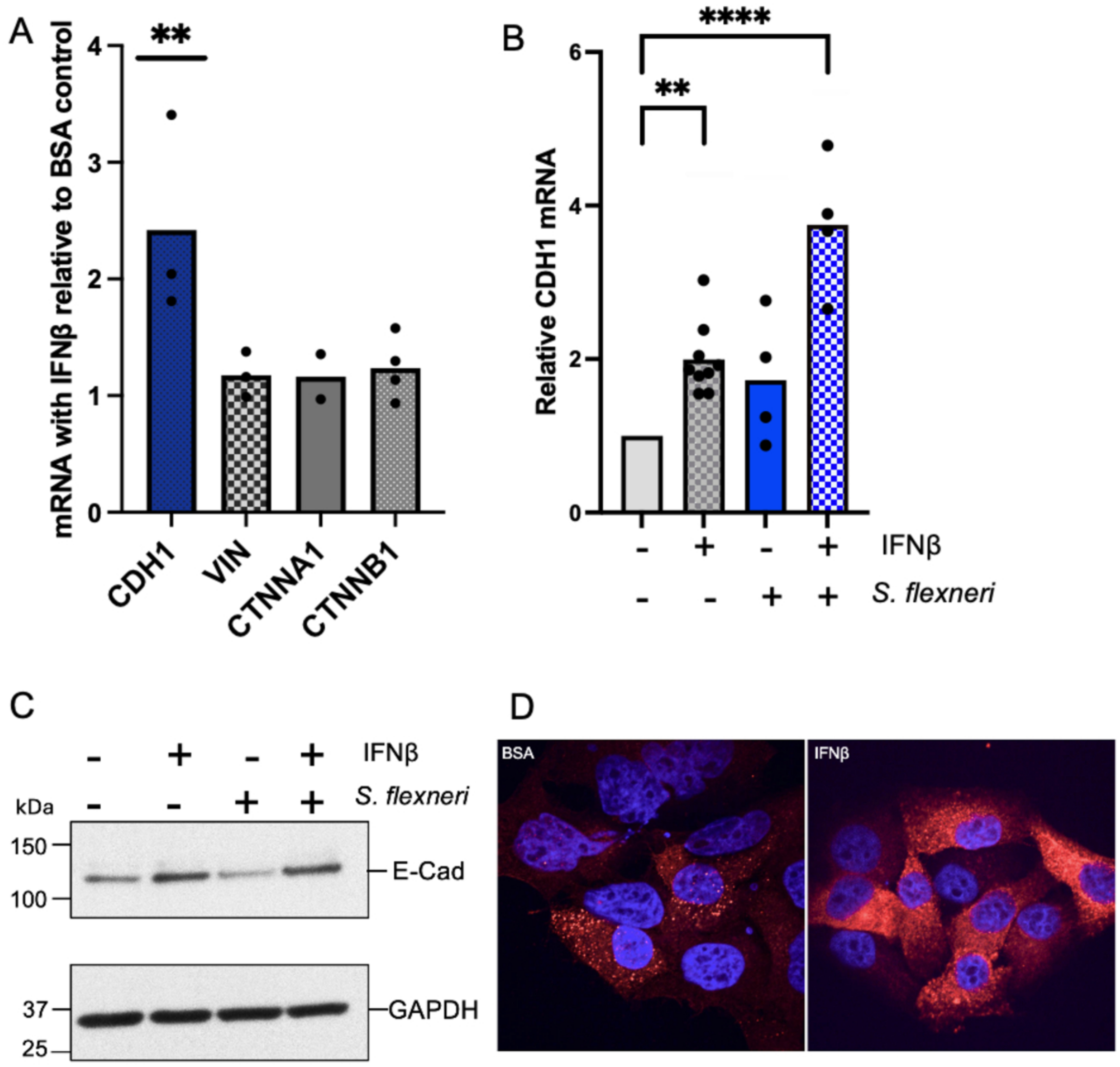
IFNβ increases E-cadherin expression in Henle-407 cells. **A.** RTqPCR was used to analyze expression of genes encoding E-cadherin (CDH1), vinculin (Vin), α-catenin (CTNNA1), and β-catenin (CTNNB1) in Henle-407 cells treated with 500U/mL IFNβ or BSA. Each dot is indicative of a biological replicate. (**) p = 0.01 by analysis of variance (ANOVA) using Graph Pad Prism. **B.** RTqPCR analysis of fold change in CDH1 expression of uninfected and *S. flexneri* infected Henle-407 cells with and without treatment with 500U/mL IFNβ for 24 h. Each dot indicates a biological replicate and indicates fold change relative to BSA. (**) p = 0.01, (****) p-< 0.00001 by ANOVA using Graph Pad Prism. **C.** Cell lysates were collected from uninfected, or *S. flexneri-*infected, Henle-407 cells treated with 1000 U/mL IFNβ or BSA for 24 h, and the proteins were separated by SDS-PAGE. Western blots were probed with α-E-cadherin or α-GAPDH (loading control) antibodies. The blot shown is representative of 3 biological replicates. D. Fluorescent microscopy was used to visualize E-cadherin in Henle-407 cells grown on coverslips and treated with BSA or 500U/mL IFNβ for 24 h. Nuclei (shown in blue) were stained with NucBlue and visualized with the 405nm excitation laser. E-cadherin (shown in red) was stained with α-E-cadherin and Alexa Fluor and visualized using 561nm excitation laser.

CDH1 levels were measured also in Henle-407 cells infected with *S. flexneri* to verify that the increase in CDH1 expression associated with IFNβ-treatment occurred during *S. flexneri* infection of the cells; CDH1 expression was increased approximately 2-fold in the IFNβ-treated uninfected cells and the increase was even greater, approximately 3.5-fold, in IFNβ-treated cells infected with *S. flexneri* (Fig. 4B). This effect of IFNβ on CDH1 gene expression correlated with a change in the E-cadherin protein level, and the amount of E-cadherin protein was increased significantly in both uninfected and *Shigella*-infected Henle-407 cells treated with IFNβ (Fig. 4C). Furthermore, there was an increase in E-cadherin on the surface of IFNβ-treated cells compared to the untreated cells, as determined by immunofluorescence (Fig 4D).

The effects of IFNβ are mediated by the transcription factor STAT1, which is activated via the JAK/STAT pathway and is important for ISG activation (58). To verify that the increase in CDH1 expression and increase in *S. flexneri* spread resulted from IFNβ activation of the STAT1 pathway, gene expression and plaque formation were measured in a STAT1 knockout (STAT1KO) HeLa cell line. Expression of CDH1 was determined in the parental and STAT1KO cells in the presence and absence of IFNβ treatment (Fig. 5). While the parental HeLa cells showed an increase in CDH1 expression (Fig. 5A), as well as in the expression of the ISG CXCL10 (Fig. 5B), there was no significant change in CDH1 or CXCL10 transcript levels in the STAT1KO when the cells were treated with IFNβ (Fig. 5A and B). Furthermore, there was no increase in plaque sizes in the STAT1KO cells infected with *S. flexneri* when the cells were treated with IFNβ (Fig. 5C). These data indicate that the increase in E-cadherin gene expression and in plaque size are induced by IFNβ activation through the STAT1 pathway; however, this does not distinguish whether the effects of IFNβ on CDH1 expression are direct or indirect, or whether other factors besides CDH1 induction play a role in the increased spread of *S. flexneri* in response to IFNβ.

**Fig. 5:**
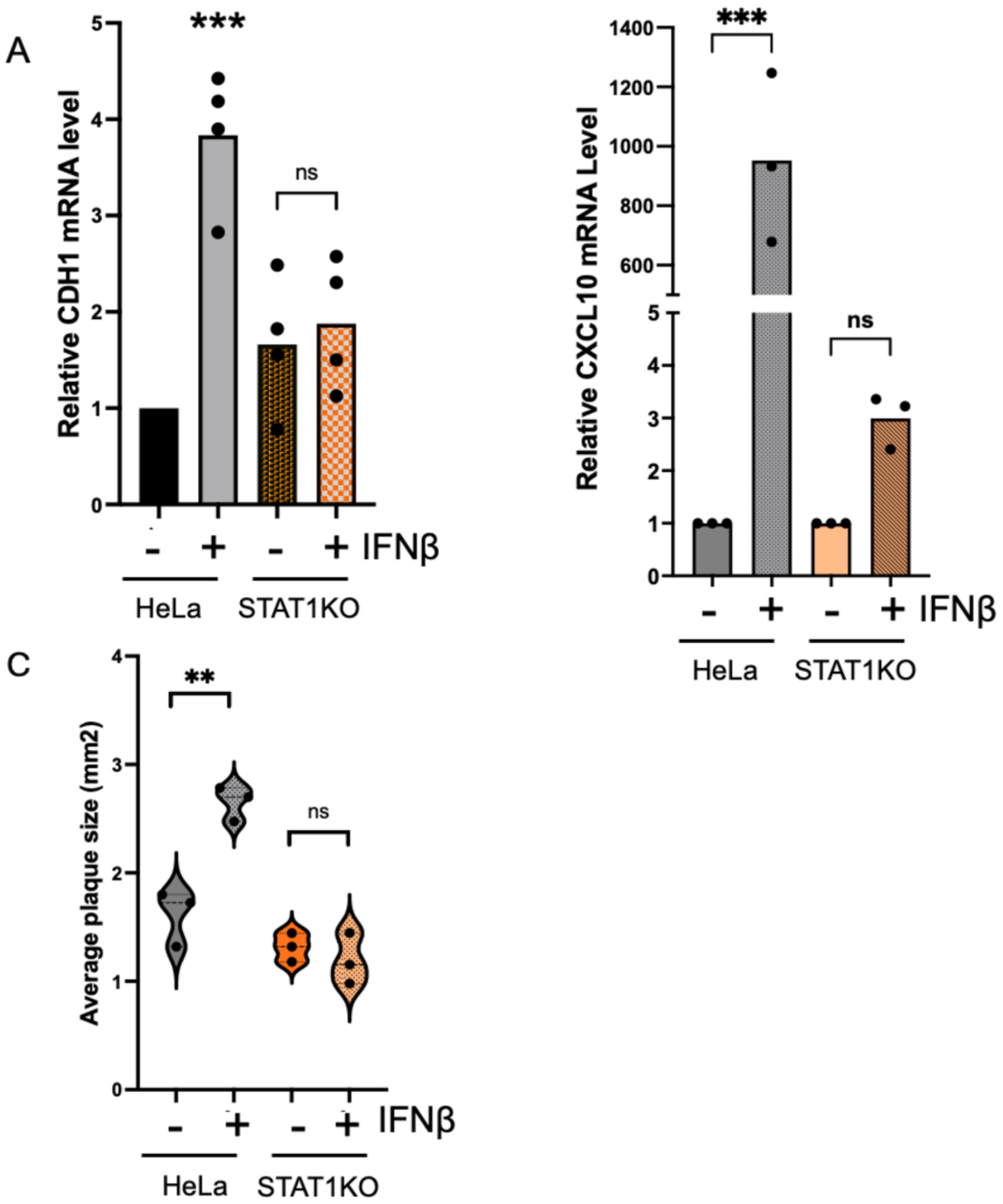
The effects of IFNβ on expression of CDH1, encoding E-cadherin, require STAT1. **A.** Fold change in E-cadherin expression in HeLa-STAT1KO and WT cell lines treated with either BSA or 500U/mL IFNβ for 24 h was determined by RTqPCR. Each dot indicates a biological replicate. (***) p < 0.001, ns indicates not significant by analysis of variance (ANOVA) done in Graph Pad Prism. **B.** CXCL10 expression was measured in the parental HeLa cells and the STAT1KO line in the presence or absence of 500U/mL IFNβ for 24 h. Each dot represents a biological replicate. (***) p < 0.001, ns indicates not significant by analysis of variance (ANOVA) done in Graph Pad Prism. **C.** Plaque assays were performed in the parental HeLa cells compared to the HeLa STAT1KO cell line. Cells were infected with *S. flexneri* at an MOI of 0.01 and incubated for 72 h. Areas of the individual plaques were determined using FIJI. Each dot indicates a biological replicate, and at least 50 plaques were measured for each condition. (**) p < 0.01, ns indicates not significant by analysis of variance (ANOVA) done in Graph Pad Prism.

To rule out that the effect of IFNβ on CDH1 expression and *Shigella* spread was specific to Henle-407 and Hela cells, which are derived from the same cervical adenocarcinoma, we tested additional transformed cells lines for CDH1 expression in the presence and absence of IFNβ, including A549 (lung adenocarcinoma) and HEK293T (human embryonic kidney) cells (Table 1 and Fig. 6). Relative to Henle-407 cells, basal expression levels in the absence of IFNβ in the cell lines ranged from 0.1 to 20-fold. All cell lines showed a significant increase in CDH1 expression following IFNβ treatment, although the magnitude of increases in CDH1 expression also varied (Fig. 6A). Plaque assays confirmed that the increase in CDH1 expression following IFNβ treatment was associated with an increase in *S. flexneri* plaque size in these cell lines (Fig. 6B).

**Figure 6.**
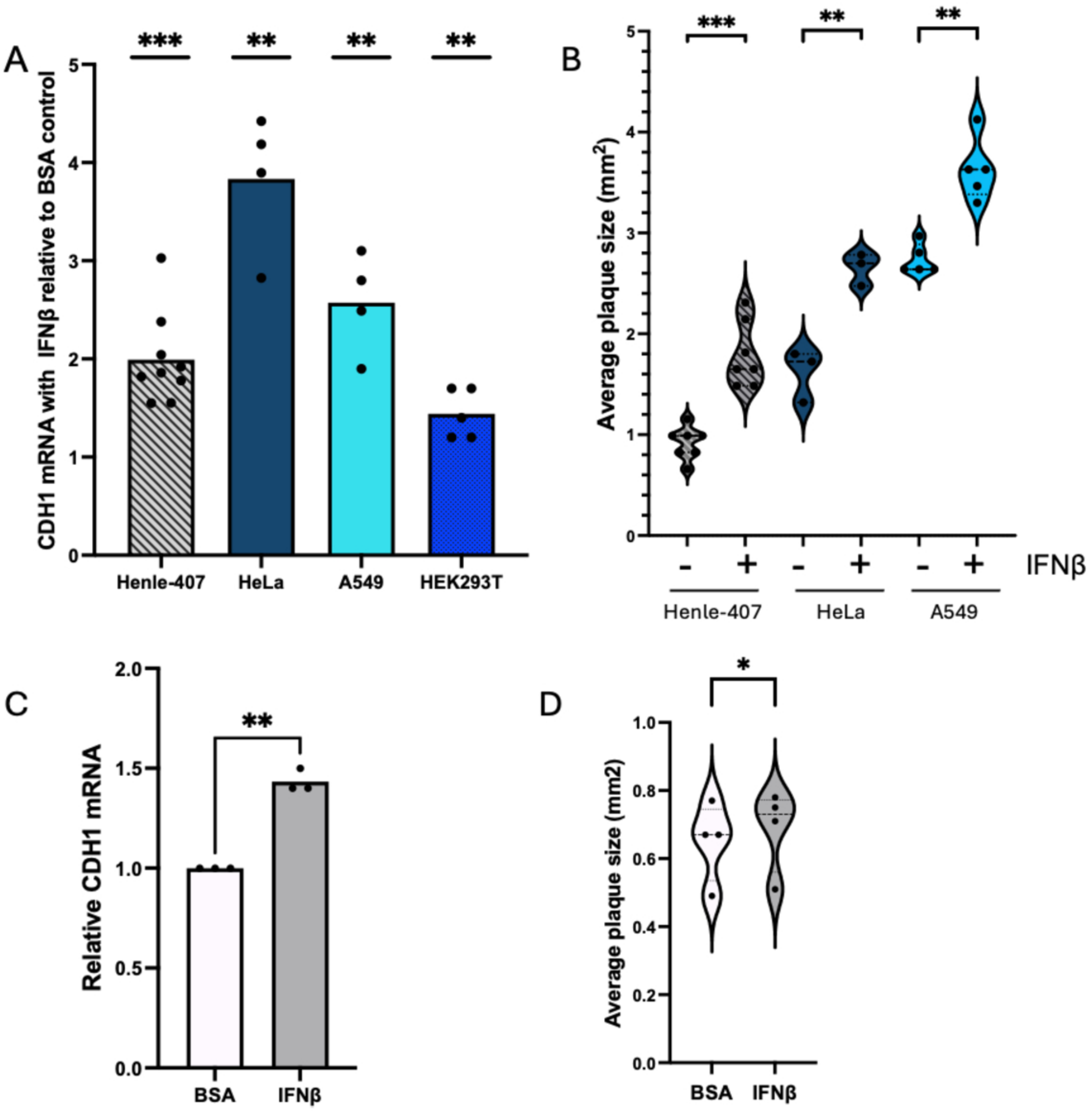
IFNβ increases CDH-1 expression and *S. flexneri* spread in cells lines. A. Fold change in CDH1 expression upon addition of IFNβ was determined by RTqPCR in HeLa, A549 and HEK293 cells. Henle-407 is shown for comparison. Significance was determined by t-test using Graph Pad Prism comparing each cell line treated with 500U/mL IFNβ relative to its BSA control. (**) p ≤ 0.01, (***) p < 0.001. B. The average *S. flexneri* plaque area was determined for Henle-407, HeLa, and A549 cells in the presence and absence of 500U/mL IFNβ after 72 h incubation. Data represent ≥ 3 biological replicates, and at least 50 plaques were measured per condition. Infected HEK293 monolayers did not remain adherent, and plaques could not be measured. Significance was determined by t-test using Graph Pad Prism comparing each cell line treated with IFNβ relative to its BSA control. (**) p ≤ 0.01, (***) p < 0.001. C. Expression of CDH1 was measured in polarized Caco2 cells grown in the presence or absence of 500 U/mL IFNβ. (**) p< 0.01. D. The average *S. flexneri* plaque size in Caco-2 polarized cells grown in the presence or absence of 500 U/mL IFNβ was measured at 24 h post-infection. Data represent 4 biological replicates, and at least 100 plaques were measured for each condition. Significance was determined by t-test using Graph Pad Prism. (*) p = 0.03.

**Table 1.** CDH1 expression varies in different in cell lines.

| **Cell Line** | **ΔCt<sup>a</sup>** | **Relative expression<sup>b</sup>** |
|---|---|---|
| Henle-407 | 12.83 ± 0.31 | 1.0 |
| A549 | 8.50 ± 1.35 | 20.2 |
| HEK293T | 9.97 ± 0.12 | 7.3 |
| HeLa | 17.13 ± 0.06 | 0.1 |
| Caco-2 (polarized) | 2.70 ± 0.69 | 1123.2 |

<sup>a</sup> Average ΔCt (CDH1−GAPDH) ≥ 3 biological replicates
<sup>b</sup> 2^-ΔΔCt relative to Henle-407 cells

While the use of transformed cell lines, including HeLa and Henle cells, have led to many important discoveries about how *Shigella spp.* cause disease, these cell lines lack the polarity, tissue characteristics, and diversity of cell types found in the human intestine. For this reason, Caco-2 polarized intestinal epithelial cell lines and human intestinal organoids were developed as model systems that more closely mimic aspects of the human intestinal epithelium (59–61). We determined the effects of IFNβ on CDH1 expression and *S. flexneri* spread in differentiated, polarized Caco-2 cells, which exhibit the brush-border microvilli and tight junctions associated with intestinal epithelial cells (59). In the Caco-2 cells, the basal CDH1 expression in the absence of interferon treatment was orders of magnitude higher than in the Henle-407 or the other cell lines tested (Table 1). A relatively modest, but significant, increase in CDH1 expression in the polarized Caco-2 cells upon addition of IFNβ was observed (Fig. 6C), suggesting that the effect of IFNβ on CDH1 expression is less when the basal CDH1 level is already high. Similarly, the increase in plaque size in *Shigella*-infected Caco-2 cells treated with IFNβ was significant (Fig. 6D), but less than in cell lines with lower basal levels of CDH1 expression (Fig. 6B).

We have demonstrated that IFNβ reduces invasion but promotes the spread of *S. flexneri* within host cell monolayers, and both effects correlate with an increase in the level of E-cadherin in the cells. To test directly whether a greater amount of E-cadherin causes the observed effects on *S. flexneri* infection, we measured invasion and spread of the bacteria when the E-cadherin level was elevated in the absence of IFNβ treatment. Henle-407 cells were transfected with a plasmid expressing E-cadherin-GFP (62) (Henle-CDH1) or with the same plasmid lacking the CDH1 gene, but expressing GFP (63) (Henle-GFP; control), and stable transfectants were obtained. In the Henle-CDH1 transfectant cells, CDH1 mRNA levels were more than 90-fold higher (Fig. 7A), and the amount of E-cadherin was approximately 5.5-fold higher compared to the untransfected wild-type strain (Fig. 7B). The addition of IFNβ to the Henle-CDH1 cells did not cause a significant further increase in CDH1 expression or E-cadherin levels (Fig. 7B). If the increase in E-cadherin levels induced by IFNβ treatment was responsible for the reduced invasion of *S. flexneri* in the monolayer, then the transfected cells overproducing E-cadherin should show a decrease in invasion, even in the absence of IFNβ. Invasion was significantly lower in the Henle-CDH1 cells without IFNβ than in either the parental cells or the Henle-GFP cells in the absence of IFNβ (Fig. 7C). No further reduction in the invasion of the Henle-CDH1 cells was observed in response to added IFNβ, consistent with the already very low invasion due to high E-cadherin in this cell line. In comparison, both the wild-type parental cells and the Henle-GFP control cells responded to IFNβ treatment by significantly reducing invasion by *S. flexneri*. (Fig. 7C). To determine whether the greater amount of E-cadherin is sufficient for an increase in *S. flexneri* cell-to-cell spread, plaque assays were performed with the parental and transfectant cells lines. The bacteria formed much larger plaques in the E-cadherin transfectant monolayers than in the wild type monolayers or the control Henle-GFP transfectant cells in the absence of IFNβ (Fig. 7D). These data show that increasing the level of E-cadherin is associated with reduced invasion and increased spread of *S. flexneri* in monolayers exposed to IFNβ, indicating that the effects of IFNβ on invasion and spread of *S. flexneri* are at least in part due to increased E-cadherin levels in response to IFNβ. Of note, there was a further increase in the size of the plaques when the E-cadherin overproducing line was treated with IFNβ (Fig. 7D), even though there was no additional increase in CDH1 expression or in E-cadherin levels following IFNβ treatment. This suggests that IFNβ may have additional effects on the spread of *S. flexneri* independent of its role in inducing a higher level of E-cadherin.

**Figure 7:**
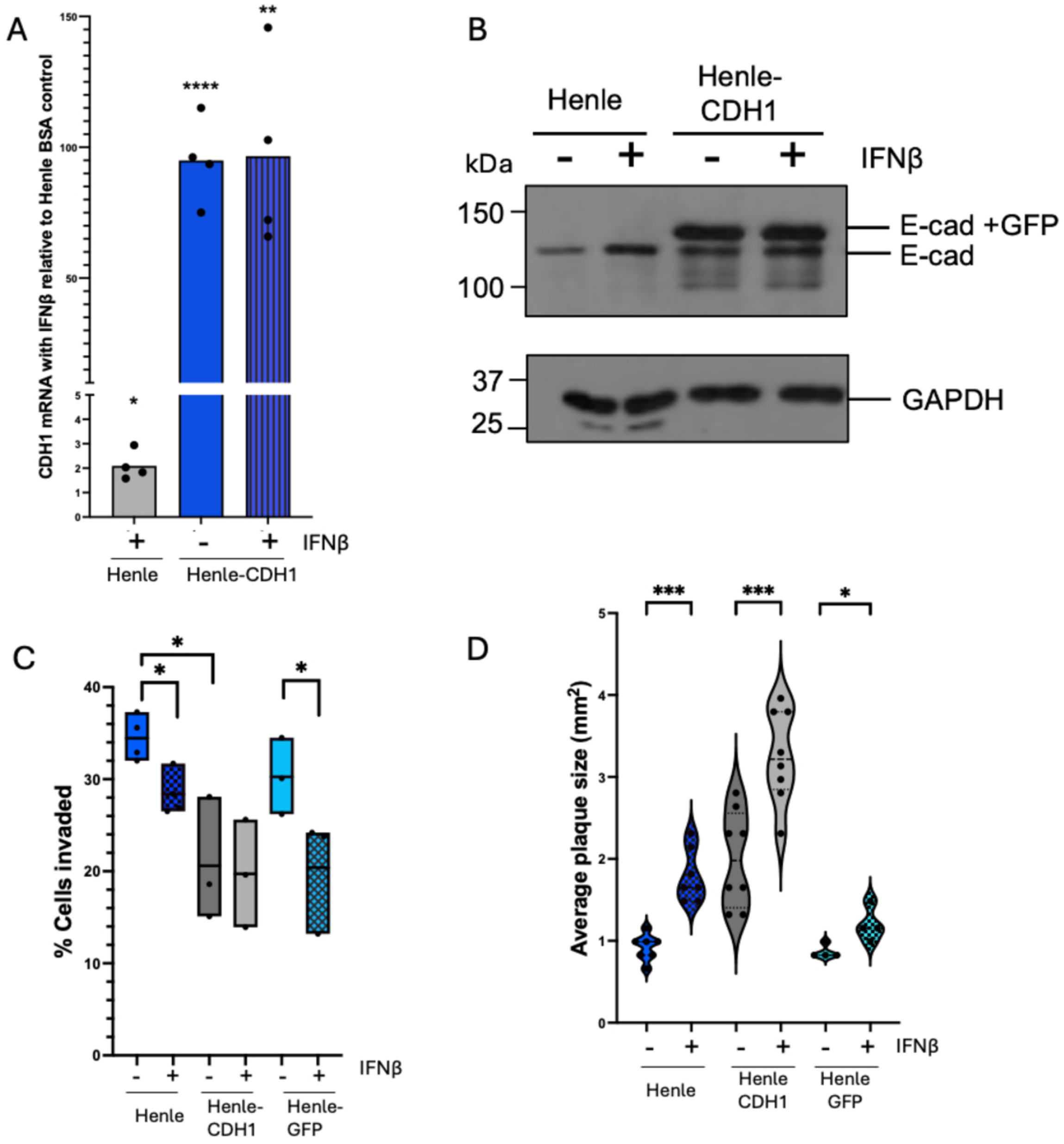
Increasing the E-cadherin levels in the absence of IFNβ in host cells increases *S. flexneri* spread. A. RTqPCR analysis of fold change of CDH1 expression for the CDH1 transfectant cell line (Henle-CDH1) compared to parent Henle-407 cells treated with 500U/mL IFNβ or BSA for 24 h. (**) p <0.01, (****) p < 0.0001 by analysis of variance (ANOVA) using Graph Pad Prism. B. E-cadherin protein expression was determined by Western blot analysis of WT Henle-407 cells and Henle-CDH1) cells that were treated with 500U/mL IFNβ or BSA. Blots were probed with antibodies against E-cadherin or GAPDH (loading control). The Western blot shown is representative of 3 biological replicates. C. *S. flexneri* invasion of Henle-407, Henle-CDH1, and Henle-GFP monolayers pretreated for 24 h with BSA or 500U/mL IFNβ was determined. Cell lines were infected with *S. flexn*eri at an MOI of 100 and incubated for 1.5 h. Cells were Geimsa stained and at least 100 cells were counted. Those that contained ≥ 3 intracellular bacteria were scored as positive. Data represent three biological replicates, (*) p < 0.05 by analysis of variance (ANOVA) done using Graph Pad Prism. D. *S. flexneri* plaque assays were performed at an MOI of 0.01 with Henle-407, Henle-CDH1, and Henle-GFP cells treated with 500U/mL IFNβ or BSA post *S. flexneri* invasion. Each dot represents a biological replicate and at least 50 plaques were measured per condition. (*) p < 0.05, (***) p < 0.001 by analysis of variance (ANOVA) using Graph Pad Prism.

Because E-cadherin is a receptor for internalin A (InlA), the *L. monocytogenes* protein that is responsible for invasion of host intestinal epithelium (64–67), we anticipated that the increase in E-cadherin associated with IFNβ treatment or overexpression of CDH1 would result in increased invasion of Henle-407 cells by *L. monocytogenes*. Invasion assays confirmed that there was increased invasion of cells by *L. monocytogenes* in IFNβ-treated cells (Fig. 8A and 8B). To isolate the effects of E-cadherin from any potential effects of IFNβ on other internalization factors, we measured invasion in the Henle-CDH1 cells, which have increased E-cadherin in the absence of IFNβ treatment. There was a significant increase in *L. monocytogenes* invasion of Henle CDH1 cells compared to the parental Henle-407 cells in the absence of IFNβ (Fig. 8A), showing that increasing E-cadherin in the host cell directly increases *Listeria* invasion efficiency. A further increase in invasion was seen when the CDH1 overexpressing strain was treated with IFNβ, indicating that IFNβ has effects on *L. monocytogenes* internalization beyond the upregulation of CDH1.

**Fig. 8:**
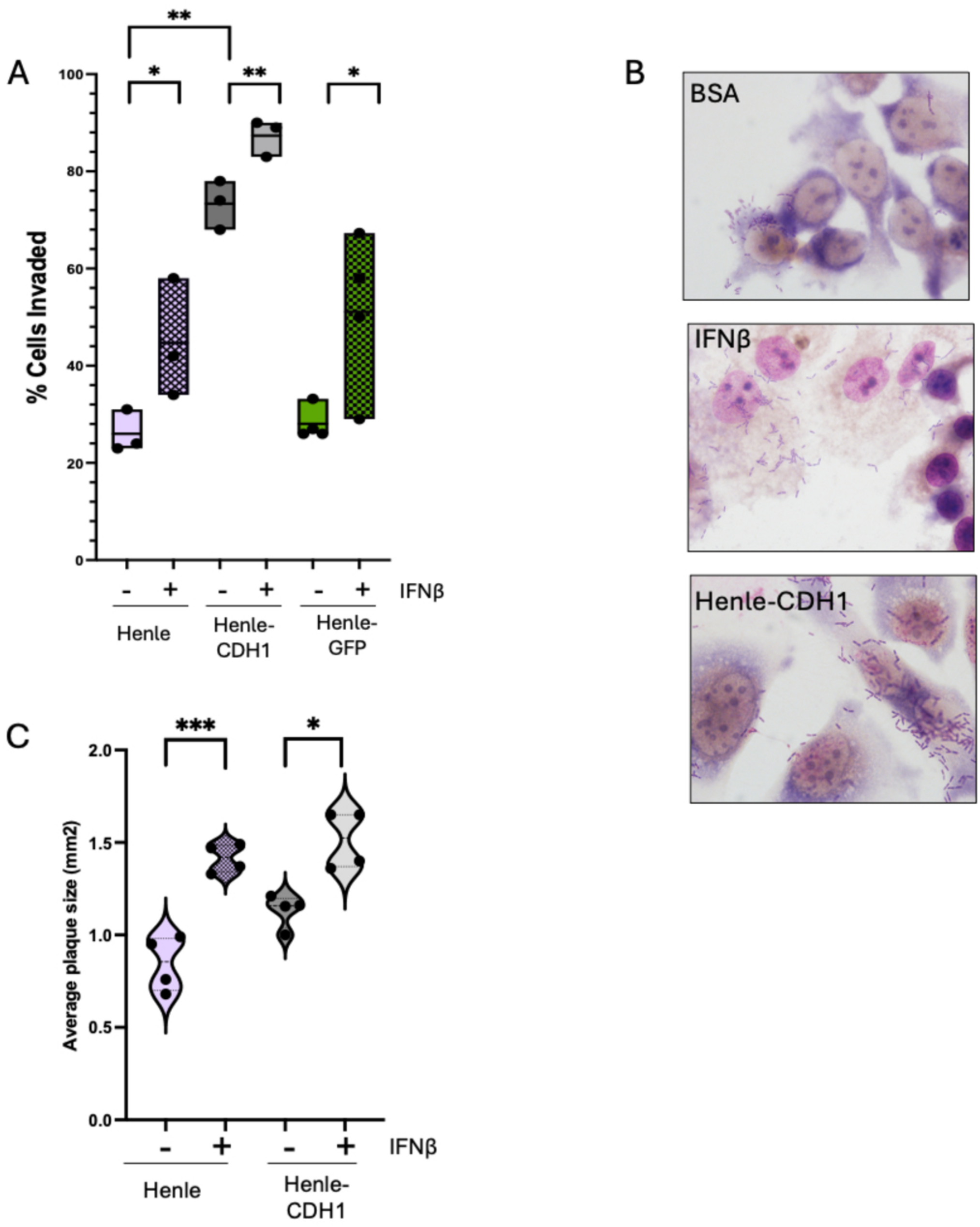
INFβ and increased E-cadherin levels in host cells increase *L. monocytogenes* infection and spread. A. The invasion of Henle-407, Henle-CDH1, and Henle-GFP monolayers by *L. monocytogenes* in the presence and absence of 500U/mL IFNβ was determined. Each dot represents a biological replicate. Invasion was determined by Geimsa staining and counting at least 100 cells. Those that contained ≥ 3 intracellular bacteria were scored as positive. (*) p <0.05, (**) p < 0.01 by analysis of variance (ANOVA) using Graph Pad Prism. B. Representative Giemsa-stained images of monolayers infected with *L. monocytogenes*. C. Average plaque size of *L. monocytogenes* plaques in Henle-407 and Henle-CDH1 cells in the presence or absence of 500U IFNβ. Each dot represents a biological replicate, and at least 50 plaques were measured per condition. (**) p <0.01, (****) p < 0.0001 by analysis of variance (ANOVA) using Graph Pad Prism.

Like *S. flexneri, L. monocytogenes* showed increased spread and produced larger plaques in the IFNβ-treated Henle-407 cells (Fig. 8C). Further, increased cell-to-cell spread correlated with elevated E-cadherin levels, as infection of the Henle-CDH1 cells with *L. monocytogenes* produced significantly larger plaques than in the parental Henle cell line, even in the absence of IFNβ (Fig. 8C). Taken together, these results indicate that IFNβ increases E-cadherin in cultured cells, and this increase affects both invasion and spread of the cytoplasmic bacterial pathogens *S. flexneri* and *L. monocytogenes*.

## Discussion

The innate immune response plays an important role in the development of shigellosis. While innate immunity is important ultimately for clearing the infection, the invasion of the colonic epithelium by *Shigella* elicits a powerful inflammatory response that contributes to damage of the intestinal wall and leakage of blood and mucus into the lumen of the gut, resulting in the bloody diarrhea that is the hallmark of this disease. *Shigella* species have mechanisms to circumvent and even take advantage of the host response. We demonstrate here that, although initial invasion of host cells by *S. flexneri* is dampened by the innate immune modulator IFNβ, the subsequent spread of the bacteria into neighboring cells is greatly enhanced by the IFNβ response, suggesting that *S. flexneri* may be co-opting an important facet of the host innate immune response in order to propagate its infectious lifecycle.

Type I IFNs, including IFNβ, have been studied extensively as mediators of innate immunity against viral infections; however, increasingly, this class of interferons has been linked to the innate immune response towards many bacterial pathogens as well. Type I IFNs elicit a variety of host responses, many of which are protective, but some of which may be detrimental or have both protective and detrimental roles in infection (45, 46). In the case of many extracellular bacterial pathogens, the type I IFN response appears to be largely protective. For example, type I IFN limits the spread of *Streptococcus pneumoniae* from the lung (68, 69), and mice lacking IFNAR1, the receptor for type I interferons, are highly susceptible to invasive *Streptococcus pyogenes* infection (70). Type I IFN also shows some protective effects against obligate intracellular pathogens (71–73). *Rickettsia spp.* induced production of type I IFN in infected cells (71, 73, 74), and the replication of the bacteria was limited by the IFN response (71, 73, 74). In contrast, for many facultative intracellular pathogens, including *Salmonella enterica* serovar Typhimurium (75, 76), *Francisella tularensis* (77), *Mycobacterium tuberculosis* (78, 79), and *L. monocytogenes* (52, 80, 81), the type I interferon response may be associated primarily with detrimental outcomes for the host (45, 46). During infection with *M. tuberculosis*, which exploits macrophages for immune evasion and intracellular growth, type I IFNs were found to promote intracellular replication and, subsequently, macrophage cell death (82–84). In *S. enterica* infection, mice that lack IFNAR1 showed a slower spread of the bacteria (76), and a type I IFN response was shown to enhance dissemination of *L. monocytogenes* in the spleen and liver during systemic infection (52, 81). However, during intestinal *Listeria* infection, type I IFN had protective effects by limiting hepatic inflammation (85, 86). Thus, while there is some correlation between bacterial lifestyle and the protective or detrimental effects of type I IFNs, the relationship is complex and appears to be pathogen dependent.

Although a type I IFN response has not been shown to occur during human infection with *Shigella spp*., there is evidence to support this response. Cultured human cells produced IFNβ following *Shigella* invasion (53, 87), and Type 1 IFNs can result from co-infection with a virus, which has been found in up to 8% of *Shigella* infections (88, 89). In areas where diarrheal diseases are endemic, viral and bacterial intestinal coinfections occur frequently, and this may be the norm, rather than the exception, in young children (90). Thus, *Shigella* is likely to encounter a type I IFN response, either as a direct consequence of the bacterial infection or as a result of a coinciding viral infection, or both, and this may have consequences for *Shigella* disease severity (91, 92). For example, rotavirus coinfection with either *Shigella* or enteroinvasive *E. coli* (EIEC), a close relative of *Shigella* with the same mechanism of pathogenesis, was associated with a far higher risk for disease than was expected based on either additive or multiplicative predictions for a double infection, suggesting significant synergy between rotavirus and EIEC/*Shigella* during coinfection (88). Interestingly, in some patient populations, rotavirus infection may offer some initial protection against superinfection with *Shigella*, as evidenced by a low incidence of coinfection (93); however, patients that were infected with both *Shigella* and rotavirus showed moderate to severe disease symptoms compared with infection with *Shigella* alone, indicating synergistic effects of coinfection (93). Our data are consistent with these findings. Although IFNβ decreased invasion of cells by *S. flexneri*, protecting against the initial infection, it enhanced subsequent cell-to-cell spread of the bacteria, consistent with more severe disease outcomes.

The increased spread of *S. flexneri* in IFNβ-treated monolayers correlated with an increase in E-cadherin in the host cells, which has been shown to be required for intercellular spread by *Shigella;* cell-to-cell spread of *S. flexneri* in a cadherin-negative cell line was significantly reduced compared with spread in the parental cell line (20). We confirmed the importance of increased amounts of E-cadherin in promoting spread of *S. flexneri* in IFNβ-treated cells by showing enhanced spread of the bacteria in cells overexpressing CDH1, even in the absence of exogenous IFNβ. However, the greater amount of E-cadherin is unlikely to be solely responsible for the increased plaque size in *Shigella*-infected monolayers in the presence of IFNβ. IFNβ-treatment of cells expressing high levels of E-cadherin resulted in even larger plaques compared to the untreated cells. Thus, other effects of type I IFN on *Shigella* infection and spread remain to be determined and will be the subject of future studies.

The effect of IFNβ on E-cadherin levels in the human intestine is likely to be complex, given the architecture and diversity of cell types in the colon. Cultured cells showed a vast range of CDH1 expression, with polarized Caco-2 cells showing expression levels that were orders of magnitude greater than cell lines commonly used in studies of *Shigella* pathogenesis. There is evidence in the literature that inducing differentiation and treating tumor cells with IFNβ leads to increased E-cadherin (94, 95), consistent with the more differentiated Caco-2 cells having higher levels of expression. Thus, it remains to be determined how IFNβ influences E-cadherin levels in the colonic epithelium during human infection and the magnitude of this effect on *Shigella* invasion and pathogenesis in the host.

*L. monocytogenes* showed a similar response to IFNβ and E-cadherin in its increased spread in monolayers, but differed from *S. flexneri* in its increased invasion of cells in response to increased E-cadherin. This was expected, since E-cadherin is a receptor for the major *L. monocytogenes* invasin InlA (65). *L. monocytogenes* can use other surface adhesins or invasins (64, 96–98), including InlB, which interacts with the hepatocyte growth factor receptor c-Met that is expressed on a large variety of host cells (96, 99), while InlA interacts with E-cadherin on a more limited subset of epithelial cells, particularly in the intestinal epithelium (65, 100). The presence of additional *L. monocytogenes* and host proteins that can interact and lead to invasion may explain how IFNβ treatment led to a further increase in *Listeria* invasion of CDH1 overexpressing cells. There is evidence for Type I IFN stimulation of the human immunoglobulin receptor FcγRIa expression during *Listeria* infection, and upregulation of this surface receptor on host cells promotes *Listeria* cell entry in the absence of other host receptors, including E-cadherin and c-Met (101).

This study highlights the complexity of the Type I IFN response of host cells and the effects, both, positive and negative, on *S. flexneri* infection. We show that IFNβ treatment increases the expression of CDH1, resulting in higher levels of E-cadherin, and there is an increase in the amount of protein and surface localization of E-cadherin. *Shigella* exploits the increase in E-cadherin to promote spread to adjacent cells, which likely increases the pathogenic potential of the bacteria in the host.

## Materials and Methods

Bacterial strains, cell lines, and plasmids are listed in Table 2.

**Table 2.** Strains, Cell Lines, and Plasmids.

| **Bacterial** | **Description** | **Reference or Source** |
|---|---|---|
| *Shigella flexneri* 2a 2457T | Wild type serotype 2a | Walter Reed Army Institute of Research |
| *S. flexneri* 2457T-pProm9 | *S. flexneri* 2457T with pProm9 | Nick Xerri and Carolyn Fisher, Payne Lab |
| *S. flexneri* 2457T-pmCherry | *S. flexneri* 2457T with pmCherry | (110) |
| *Listeria monocytogenes* EDG-e | Wild type | Ian Roberts, University of Manchester |
| **Human** | **Description** | **Reference** |
| Henle- 407 | Intestinal 407, CCL-6 | ATCC |
| HeLa | Human epithelial cell line | Abcam |
| HeLa-STAT1KO | HeLa STAT1 knockout | Abcam |
| HEK 293 | Human embryonic kidney | Jon Huibregtse, UT Austin |
| A549 | Human alveolar basal epithelial cell line | ATCC |
| Caco-2 | Intestinal cell line | ATCC |
| **Plasmids** | **Description** | **Reference** |
| pcDNA3.1 (+) eGFP | Eukaryotic GFP expression plasmid | Addgene #129020, a gift from Jeremy Wilusz (63) |
| pcDNA3.1 E-cadherin-GFP | pcDNA3.1 expressing E-cadherin fused to GFP | Addgene #28009, a gift from Jennifer Stow (62) |
| pProm9 (GFP) | Bacterial GFP expression plasmid | Nicholas Xerri and Carolyn Fisher, Payne Lab |
| pmCherry | Bacterial mCherry expression plasmid | Clontech/Takara #632522 |

### Bacterial Growth Conditions

*Shigella flexneri* 2457T and *Listeria monocytogenes* EDG-e were maintained at -80°C in tryptic soy broth (TSB) (BD Difco) + 20% (vol/vol) glycerol. For *S. flexneri*, frozen stocks were streaked onto Congo red agar (TSB with 1.5% Bacto agar, (BD Difco) and 0.01% Congo red dye) and grown overnight at 37°C. Isolated colonies that were red in color (102, 103) were inoculated into Luria-Bertani broth (LB, 1% tryptone, 0.5% yeast extract, 1% NaCl) and grown overnight at 30°C with shaking. The overnight cultures were subcultured 1:100 into LB broth and grown to mid-log phase (OD650 of ∼ 0.6) at 37°C with shaking for all assays. *L. monocytogenes* stocks were streaked onto BHI agar (BD Difco), and isolated colonies were inoculated in BHI broth (BD Difco) and grown at 37°C as described for *S. flexneri*.

### Cell Culture

Henle-407, HeLa, A549, HEK293, and Caco-2 cell lines were maintained and passaged in complete minimal essential medium (MEM) (Gibco) with 10% Bacto-tryptone phosphate broth (BD Difco), 10% (vol/vol) fetal bovine serum, Glutamax (Gibco), and 1x nonessential amino acids (Gibco) in T-25 cell culture flasks (25 cm^2^/flask, Corning) incubated at 37°C in 5% CO2. For polarized Caco-2 cells, 6.5 mm Transwells (Corning) were prepared by applying a 1:50 dilution of Matrigel (Corning) in ice-cold PBS and incubating for 1hour at 37°C. The residual PBS was aspirated, and 100µL of ∼2 x 10^6^ cells/mL were seeded onto the transwells and incubated at 37°C in 5% CO2 for 1hour prior to addition of medium to the bottom chamber. After 24 h incubation, the medium was changed to differentiation medium (MEM + 2 mM sodium butyrate) (104, 105) and incubated for an additional 48h. Differentiation was verified by RT-qPCR analysis of ALP1 levels as described by Natoli et al. (106).

### Invasion and plaque assays in monolayers

Invasion assays were performed to determine the number of intracellular bacteria as described by Hale and Formal with modifications (107). Henle-407, HeLa, HEK293, and A549 cells were seeded at 3x10^5^ cells per well in 6-well polystyrene plates (9.6 cm^2^/well) (Corning) and incubated at 37°C until semiconfluent (75-80%). Where indicated, 500U/mL interferon β (IFNβ) (PBL assay science, Lot 7600) was added to the monolayer 24 h prior to invasion. The carrier, 1% BSA in PBS, was added as the no IFNβ control in all experiments. To determine invasion, bacteria were added at an MOI of 100 and centrifuged onto the monolayer at 220 x g for 10 min. The plates were incubated for 30 min at 37°C with 5 % CO2 and then washed 4 times with 2 mL of Dulbecco phosphate buffered saline (DPBS: 2.7 mM KCl, 137 mM NaCl, 1.8 mM KH2PO4, 10 mMNa2KPO4) to remove extracellular bacteria. Complete MEM supplemented with 20 µg/mL gentamicin was added, and the cells were incubated for 1 hour to kill any remaining extracellular bacteria. The infected monolayers were washed with DPBS and lysed by adding 1 mL of 0.1% TritonX-100 (Sigma) and incubated for 10 min at room temperature. Tenfold serial dilutions of both the inoculum (input) and lysate (output) were plated on Congo red agar. Percent invasion was calculated by dividing the output bacterial cell count by the input (output CFU/input CFU). Alternatively, the percent of cells invaded was calculated using the same infection protocol, but the infected cells were Giemsa stained, and at least 100 cells were visualized. Those that had 3 or more internal bacteria were counted as infected, and the percent of cells infected was expressed as the number of infected cells divided by the total number of cells visualized. Statistical significance for at least three biological replicates was determined by ANOVA using Graph Pad Prism.

Plaque assays were performed as previously described in Oaks et al. (108) with the following modifications. Semiconfluent (85-90%) monolayers were infected at an MOI of 0.01, or 0.005 where indicated. IFNβ was added to the gentamicin-supplemented medium after invasion, and the infected monolayers were incubated at 37°C in 5% CO2 for 72 h. The cells were fixed with 80% methanol, stained with 0.5% crystal violet w/v (Sigma) in 25% methanol, and washed once with distilled H2O to remove excess stain for visualization of clear plaques in the monolayer. Plaque sizes were determined using Image J (109). Statistical significance for at least three biological replicates with at least two technical replicates each was determined by ANOVA using Graph Pad Prism.

For imaging the area of infection of individual plaques, the monolayer was infected with *S. flexneri* expressing mCherry (2457T/pmCherry) as above, then fixed with 4% paraformaldehyde. The monolayer cells were permeabilized with 0.1% Triton X-100 in PBS, and then stained with DAPI (Invitrogen-D1306) diluted to 300 nM in 2% (w/v) BSA/PBS (110) to visualize host cell nuclei. The stained monolayers were imaged with a fluorescent stereomicroscope (Nikon SMZ25).

### Plaque assays with polarized Caco-2 cells

To measure plaque in polarized Caco-2 cells grown on transwells, the procedures were modified as follows. Transwells with confluent polarized monolayers were infected basolaterally with *S. flexneri/*pmCherry at an MOI of 0.01 by adding the bacterial culture in saline to the inverted transwell and incubating in the inverted position for 1h 37°C in 5% CO2. The transwells were returned to the normal position in the chamber and washed four times with 100 µL PBS in the top chamber and 600 µL PBS in the bottom chamber. Fresh DMEM with 2 mM sodium butyrate and 20 µg/mL gentamicin and either 500 U/mL IFNβ or BSA carrier was added, and the plates were incubated for an additional 24 h at 37°C with 5% CO2. The transwells then were washed once with 100 µL PBS in the top chamber, and 600 µL in the bottom chamber, and 4% paraformaldehyde in PBS was applied. Transwells were fixed for 15 min at 37°C in 5% CO2. After fixation, transwells were washed once with PBS, excised with a razor blade, and mounted cell-side up onto a glass slide containing 40 µL of ProLong Glass with NucBlue mounting medium (Invitrogen). Twenty µL of mounting medium was added on top of the transwell surface and a coverslip (VWR VistaVision 1.5) applied. Samples were cured in the dark at room temperature for 3 days. The entire transwell surface (Corning 3464) was imaged at the Center for Biomedical Research Support Microscopy and Imaging Facility at UT Austin with a Nikon W1 spinning disk confocal microscope, using the 407 nm and 561 nm excitation lasers and a 20x objective. Images were acquired with automated tile scanning and stitched together using NIS elements to produce a composite image of the whole transwell. Plaques were identified as clearings in the monolayer surface that contained distinctly red edges, corresponding to *S. flexneri* 2457T/pmCherry fluorescence. The areas of the plaques were determined with NIS Elements software.

### Phalloidin Staining

Henle-407 cells were stained with phalloidin as described by Carpenter et al. (111) with modifications. The cells were grown on coverslips to 50-60% confluence. Uninfected cells were treated with 500U/mL IFNβ or 1% BSA for 4 h before staining. For cells with *S. flexneri,* the Henle-407 cells were infected with *S. flexneri* 2457T/pProm9-GFP for 30 min at 37°C with 5 % CO2, and then incubated in medium supplemented with gentamicin for 4 h. The cells were then washed 4 times with DPBS, fixed with 4% paraformaldehyde for 5 min at room temperature, and permeabilized with 0.1% Triton X-100 for 5 min at room temperature. Cells were blocked in 1% BSA in DPBS for 30 min. One hundred microliters of 0.2 μg/mL phalloidin-tetramethyl rhodamine isocyanate (TRITC, Sigma-Aldrich) in 1% BSA in PBS was added to the coverslip for 30 min. After incubation, the coverslips were washed and mounted onto a clean glass slide using Prolong Glass Antifade Mountant with NucBlue. Microscopy was performed at the Center for Biomedical Research Support Microscopy and Imaging Facility at UT Austin using a Nikon W1 spinning disk confocal microscope with a Yokogawa W1 scanning head and 561nm (phalloidin and Alexa Fluor 594) and 408nm (DAPI) excitation lasers. Images were obtained at 100 x with oil immersion and range-adjusted using FIJI/Image J (109). Actin tails in phalloidin-stained monolayers were reported as a percentage of the total number of *S. flexneri* in the cells which had visible tails. Statistical significance was determined by t-test using Graph Pad Prism.

### Immunofluorescence

Immunofluorescence to determine E-cadherin localization in the Henle-407 cells was carried out using a modification of the procedure of Chen et al. (112). Henle-407 cells were grown on coverslips until 50-60% confluent, then treated with either IFNβ or 1% BSA for 24 h. The cells were then fixed onto slides with 4% paraformaldehyde for 15 min at room temperature and washed 3 times with DPBS. Cells were blocked in 3% BSA (w/v) in PBS for 15 min, and primary antibody (E-cadherin # 14472, Cell Signaling) was added and incubated overnight at 4°C. The following day, secondary antibody (Invitrogen, Alexa fluor 594) was added, and the coverslips containing the cells were mounted on the microscope slide using Prolong Glass Antifade Mountant with NucBlue.

### Transfection of Henle-407 cells

Henle-407 cells at 75%-80% confluency were transfected with 3 µg of pcDNA3.1 E-cadherin-GFP DNA or the control plasmid lacking CDH1 (pcDNA3.1 (+) GFP (62, 113). The DNA was mixed with 5, 9, or 15 µg of polyethyleneimine (PEI) in a final volume of 200 µl of MEM and incubated for 20 min at room temperature. The DNA/PEI mixtures were added to the Henle-407 monolayers in 35-mm diameter plates and incubated for 6 h at 37°C with 5% CO2. The monolayers were then washed with DPBS, and complete MEM was added to the transfected cells. The cells were allowed to recover for 48-72 h at 37°C with 5% CO2 and then washed twice with DPBS and trypsinized with 500 µl trypsin (Sigma). Cells were sorted based on GFP fluorescence using the Center for Biomedical Research Support Flow Cytometry BD FACS Aria Fusion SORP Cell Sorter with assistance from the center. GFP positive cells were allowed to recover in complete MEM for 72 h at 37°C with 5% CO2. The transfected cells then were treated with 400 µg/mL Geneticin (G418, Invitrogen) for selection of cells that contained integrated plasmid DNA. Selection was kept on the transfected cell lines throughout use.

### RTqPCR

RNA for RT-qPCR was collected from untreated (BSA only) or IFNβ**-**treated cultured cells. Complete MEM medium containing 1000 U/mL IFNβ or 1% BSA was added to 90-100% confluent monolayers of cells for 24 h. To collect RNA from *S. flexneri*-infected cells, the bacteria were added at an MOI of 1, and the protocol for the invasion assay was followed as described above. IFNβ was added 1h after the addition of gentamicin, and the infected monolayers were incubated for an additional 24 hour. RNA was collected using RNA STAT-60 (Tel-Test, Inc), following the protocol of Mey et al. (114). RNA pellets were suspended in RNase-free water followed by Turbo DNase (Invitrogen) treatment following the manufacturer’s protocol. Samples were stored at -20°C until further use.

RNA concentrations were determined using a Nanodrop, and 2 µg was used for cDNA synthesis with a high-capacity cDNA Reverse Transcription Kit from Applied Biosystems following the manufacturers protocol. SYBR Green (Thermo Fisher Scientific) quantitative PCR (qPCR) was performed with 2.5 µL of a 1:10 dilution of cDNA as the template using a Quant-Studio 7 Flex PCR system. Primers are listed in Table 3. Relative expression of genes was calculated by using the threshold cycles (ΔΔC_T_) method. Human gene expression was normalized to 18s rRNA and GAPDH, and *S. flexneri* gene expression was normalized to *secA*. Statistical significance was determined by ANOVA using Graph Pad Prism.

**Table 3.**
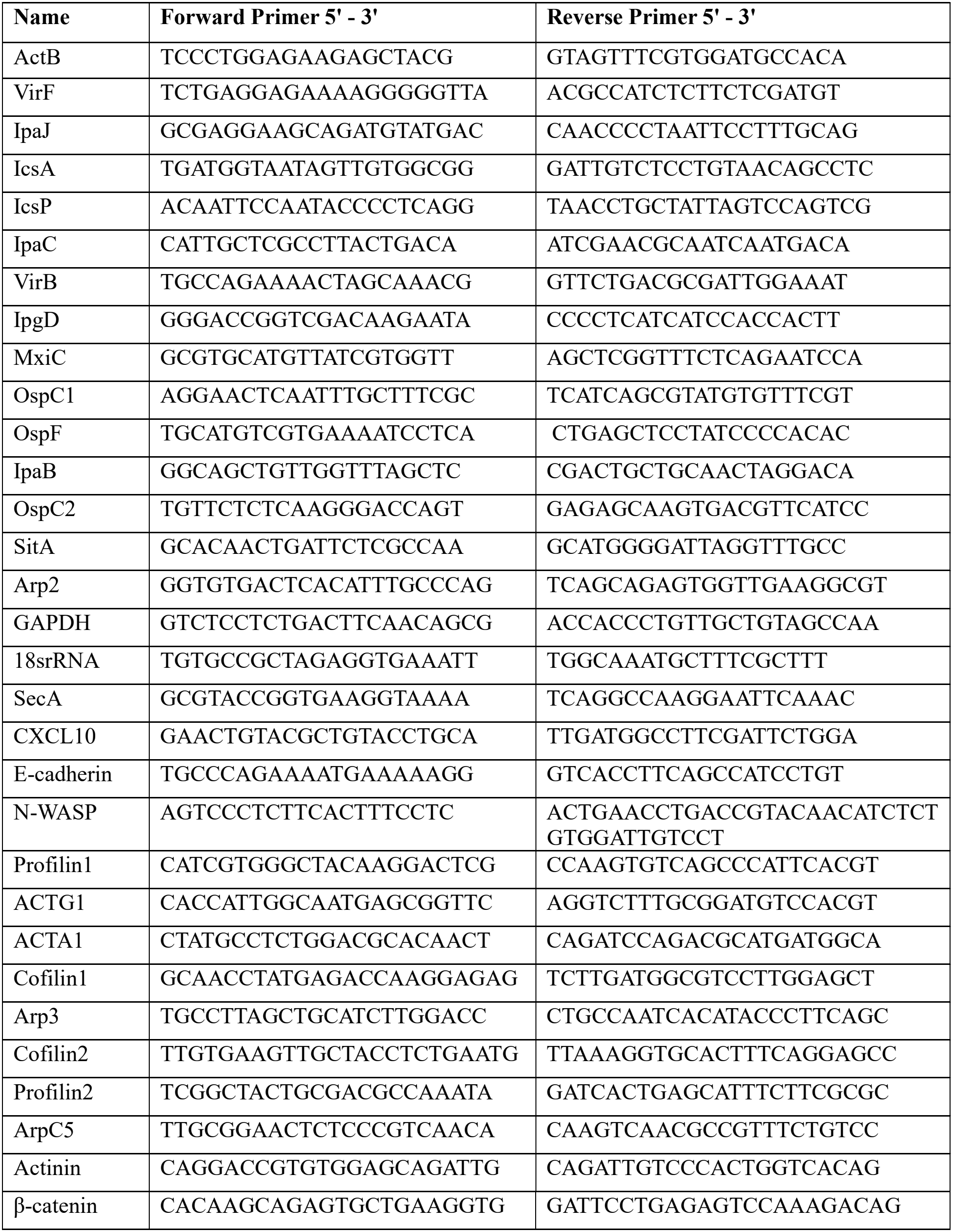
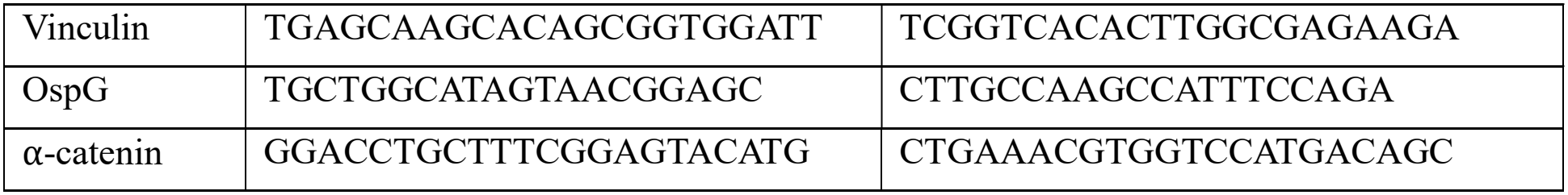
RT-qPCR Primers.

### Protein isolation and analysis

Monolayers were lysed using an NP-40 lysis buffer (100 mM Tris pH 7.5, 100 mM NaCl, 1% NP-40, 10 mM DTT, 1 Pierce Protease Inhibitor Mini Tablet (Thermo Fisher Scientific)). The lysates were centrifuged at 12,000 rpm at 4°C for 15 min to pellet the cell debris and the supernatant was collected and put on ice. The supernatant protein concentration was determined using Bio-Rad Protein assay per the manufacturer’s protocol (Bio-Rad).

For Western blotting, Henle-407 cell lysates were separated on 10-12% polyacrylamide SDS gels. After electrophoresis, proteins were transferred to a nitrocellulose membrane and incubated with either anti-E-cadherin antibody (Abcam) or anti-GAPDH (Cell Signaling Technology).

Primary antibody binding was detected using horseradish peroxidase-conjugated anti-rabbit secondary antibody (Cell Signaling Technology). HRP signal was detected by film using Pierce ECL Detection Kit (Thermo Fisher Scientific). Quantitation of Western blots was done using FIJI as s described by Kago et al. (115).

## Acknowledgements

This work was supported by grant R35 AI01935 from the National Institutes of Health. We thank Jaquelin Dudley for helpful discussions and reagents.

